# Primary H3N2 Influenza Virus Exposure Shapes Subsequent Responses to Wild-Type and COBRA HA Vaccination

**DOI:** 10.64898/2026.12.22.775976

**Authors:** Dhrishya Dharmapal, Ted M. Ross

## Abstract

Influenza virus infects 5–15% of the global population annually and remains a major cause of respiratory disease. Its high mutation rate drives continuous antigenic drift, presenting a major challenge to the development of broadly protective or universal influenza vaccines. Computationally optimized broadly reactive antigens (COBRA) are designed using layered consensus sequence methodologies to generate HA antigens capable of eliciting broad reactivity against diverse influenza strains. In this study, we used serum-based immune assays, B-cell ELISpot, and bulk RNA sequencing to evaluate immune responses in mice with distinct H3N2 pre-immunity backgrounds following vaccination with recombinant COBRA or wild-type HA antigens to determine how primary influenza virus antigenic exposure influences immune responses to subsequent vaccination. Mice were infected with primary H3N2 influenza virus and vaccinated with antigenically similar HA antigens had a reduction in the breadth of antibody responses, supporting the role for immune imprinting in shaping vaccine-induced immunity. Pre-immune mice vaccinated with COBRA HA vaccines had antibodies that recognized a broader number of H3N2 influenza viruses than mice vaccinated with wild-type HA proteins. Overall, the use of COBRA HA immunogens partially overcomes imprinting-associated immune bias.

## INTRODUCTION

Influenza viruses have caused multiple pandemics throughout human history and continue to be a major cause of seasonal respiratory disease (Taubenberger & Morens, 2010). In temperate regions, influenza activity typically peaks during the winter months, resulting in substantial morbidity and mortality each season. Vaccination remains the most effective strategy for preventing influenza virus-associated illness, hospitalization, and death, particularly among older adults, immunocompromised individuals, and other high-risk populations (Foppa et al., 2015; Havers et al., 2016; Hurwitz et al., 2000; Kostova et al., 2013; Zhu et al., 2025). However, annual vaccination is recommended because influenza viruses continuously evolve through antigenic drift, necessitating periodic updates to vaccine strains and limiting the durability of vaccine-induced protection(Gulati et al., 2013). Despite these annual updates, vaccine effectiveness varies considerably from season to season, ranging between 20-60% in the United States over the past two decades (Ferdinands et al., 2021; Frutos et al., 2025; Hurwitz et al., 2000; Jackson et al., 2017; Maloney et al., 2026; Osterholm et al., 2012). This variability is driven by multiple factors, including antigenic mismatch arising from viral evolution between vaccine strain selection and vaccine administration, adaptive mutations acquired during egg-based vaccine production, and host immune imprinting (Ashraf et al., 2025; McLean & Belongia, 2021).

Immune imprinting refers to the propensity of the immune system to preferentially recall memory responses established during a primary antigen exposure when subsequently challenged with antigenically related variants (Edler et al., 2024; Ma et al., 2025). Since influenza viruses undergo continuous antigenic drift, repeated infection and vaccination expose individuals to related, but antigenically distinct, HA proteins throughout life. Depending on the antigenic similarity between the vaccine antigen and the imprinting strain, vaccination may preferentially recall pre-existing memory B cells or recruit naïve B cells that recognize newly emerged epitopes, thereby influencing the magnitude and breadth of the antibody response (Maltseva et al., 2024).

Computationally optimized broadly reactive antigen (COBRA) hemagglutinins (HA) were developed to elicit immune responses that broaden protection against antigenically diverse influenza viruses. COBRA HA proteins are generated using an iterative consensus-building approach that incorporates HA sequences from viruses circulating over a defined time period to produce immunogens with broad antigenic coverage (Allen et al., 2026; Allen & Ross, 2022; Huang et al., 2021; Shi et al., 2024). However, whether COBRA HA vaccines can overcome immune imprinting and broaden antibody responses in individuals with distinct influenza immune histories remains unclear.

The objective of this study was to determine how distinct H3N2 immune imprinting backgrounds influence humoral immune responses following vaccination with recombinant HA antigens. Mice were first infected with one of three historical H3N2 influenza viruses representing antigenically distinct eras of H3N2 evolution before receiving three immunizations with either a COBRA HA protein (NG5), designed using H3N2 HA sequences circulating between October 2018 and April 2021, or a wild-type comparator HA derived from the A/Hong Kong/2671/2019 H3N2 influenza virus. This experimental design enabled direct evaluation of how pre-existing immune memory influenced vaccine-induced antibody responses using serum and B-cell based assays along with BCR-repertoire studies. Overall, these findings demonstrate that primary H3N2 immune imprinting shapes the magnitude and breadth of HA-specific antibody responses following vaccination and that COBRA HA vaccination broadens antibody responses compared with the wild-type HA vaccination.

## MATERIALS AND METHODS

### Viruses

Influenza viruses were obtained from either the U.S. Centers for Disease Control (CDC), the Biodefense and Emerging Infections Resources Repository (BEI Resources), the Influenza Reagents Resource (IRR), or provided by Virapur (San Diego, CA, USA). The viruses were passaged in embryonated chicken eggs following World Health Organization (WHO) recommended protocols (Eisfeld et al., 2014). Upon receipt, virus stocks were quantified via hemagglutination assay, made into single-use 1 mL aliquots, and stored at −80 ◦C for future use. The H3N2 viruses used in this study include: A/Port Chalmers/1/1973 (PC/73), A/Panama/2007/1999 (PN/99), A/Switzerland/9715293/2013 (SW/13) (clade 3c.3a), A/Hong Kong/4801/2014 (HK/14) (clade 3c.2a), A/Hong Kong/2671/2019 (HK/19) (clade 3c.2a1b.1b), A/Tasmania/503/2020 (TS/20) (clade 3c.2a1b.2a.1), A/Darwin/9/2021 (DR/21) (2a), A/Massachusetts/18/2022 (2a.3a.1) (MA/22), and A/District of Columbia/27/2023 (DC/23) (2a.3a.1).

### Hemagglutinin proteins

NG5 COBRA HA was designed from wild-type HA sequences that circulated from October 2018 – April 2021(Allen et al., 2026). Soluble HA proteins representing A/Hong Kong/2671/2019 (H3N2) influenza virus or the COBRA H3 NG5 HA protein were designed and produced as previously described (Allen et al., 2026). To generate soluble HA proteins, amino acids covering the HA ectodomain were fused in frame with a 27-residue T4 fold-on trimerization domain from the bacteriophage T4 fibritin (Ecker et al., 2020; Lu et al., 2014), an AviTag sequence to enable site specific biotinylation (Ecker et al., 2020), followed by six histidine residues at the COOH terminus for affinity purification and cloned into the pcDNA3.1+ plasmid (Azenta, South Plainfield, NJ, USA) (Allen et al., 2026; Huang et al., 2021). Soluble recombinant HA (rHA) proteins were purified from the supernatants of HEK293T cells following transient transfection as previously described (Ecker et al., 2020).

### Vaccinations and influenza virus infections in mice

Immunologically naïve female BALB/c mice, *Mus musculus*, (6–8 weeks old) were obtained from The Jackson Laboratory (Bar Harbor, ME, USA). Mice were housed in microisolator caging, provided access to water and food *ad libitum* throughout the duration of the study and cared for following the USDA guidelines for laboratory animals. The procedures used in this study were approved by the Cleveland Clinic Institutional Animal Care and Use Committee (IACUC) (protocol #2935) prior to implementation.

Mice (n=99) were randomly assigned to three groups (n=33/group) and infected intranasally with PC/73 (1×10^4^ plaque-forming units [pfu]), PN/99 (1×10^5^ pfu), or SW/13 (1×10^5^ pfu) H3N2 influenza virus in 50 µL sterile PBS (Thermo Fisher, Waltham, MA, USA). Mice were weighed daily for 5 days post-infection to monitor disease progression. Beginning 30 days post-infection, mice were immunized intraperitoneally in a prime-boost-boost regimen at 28-day intervals. Within each pre-immune group, half the mice received 50 µg COBRA NG5 rHA and half received 50 µg A/Hong Kong/2671/2019 rHA, each formulated in 100 µL sterile PBS and mixed 1:1 (v/v) with 2% Alhydrogel adjuvant (Invivogen, San Diego, CA, USA); the final dose was administered without adjuvant. In parallel, naïve mice (n=7/group) received three vaccinations with either COBRA NG5 rHA or HK/19 rHA. Blood was collected by submandibular puncture 14 days after infection and each vaccination. Three days after the final vaccination, three mice/group were euthanized for spleen collection. Ten weeks after the final vaccination, pre-immune mice were challenged intranasally with 1.75×10^6^ pfu DC/23 influenza virus. Mice were monitored daily for 14 days for weight loss and clinical signs, and lungs from three mice/group were collected on day 3 post-challenge. Remaining mice were euthanized at study completion. Spleens were processed into single-cell splenocyte suspensions using C-tubes and a gentleMACS Octo Dissociator (Miltenyi Biotec, Bergisch Gladbach, Germany) and cryopreserved in 10% DMSO. Lungs were flash-frozen on dry ice and stored at −80°C.

### Hemagglutinin Inhibition (HAI) Assay

The protocol for HAI was adapted from the WHO Laboratory Influenza Surveillance Manual (World Health Organization., 2011). Briefly, non-specific inhibitors in sera were inactivated by incubating sera with receptor-destroying enzyme (RDE) (Denka Seiken, Co., Tokyo, Japan) overnight at 37 °C. RDE was inactivated at 56 °C for 30–45 min and sera diluted to a final sera concentration of 1:10 with PBS. Guinea pig blood was used for the assay. RBCs were washed fresh, diluted to 0.75% in PBS and used the same day. Diluted RBCs and viruses were supplemented with 20nM Oseltamivir, a neuraminidase inhibitor. RDE-treated sera were serially diluted in PBS two-fold across 96-well V-bottom microtiter plates. An equal volume (25 μl) of diluted virus, titer adjusted beforehand via hemagglutination assay to a concentration of 8 hemagglutination units (HAU)/50 μl, was added to each well. The plates were covered and incubated at room temperature for minutes, followed by 1 hour incubation with 50uL 0.75% RBC suspension at room temperature. The HAI titer was determined by the reciprocal dilution of the last well that contained non-agglutinated RBCs. Negative serum controls were included for each plate.

### Total IgG Enzyme-linked Immunosorbent Assay (ELISA)

High-affinity 96-well flat bottom enzyme-linked immunosorbent assay (ELISA) plates were coated with 0.5ug/mL of a recombinant H3 antigens in ELISA carbonate coating buffer (50 mM carbonate buffer, pH 9.5) overnight at 4°C. The plates were washed and non-specific binding blocked with 1% bovine serum albumin (BSA) in PBST solution for 2 hours at room temperature (RT). The coated plates were incubated with serially diluted serum samples overnight, washed and probed with goat anti-human IgG horseradish peroxidase-conjugated secondary antibody at a 1:4000 dilution for 2 h at 37°C. This was followed by washing and incubation with 100 μL of 0.5mg/mL o-phenylenediamine dihydrochloride (OPD) solution in 0.05 M phosphate-citrate buffer, pH 5.0, with 0.012% H_2_O_2_ for 15 min at 37°C. The reaction was terminated with 100uL 1M sulfuric acid. Colorimetric absorbance was measured at 492 nm. ELISA endpoint titer was identified as the dilution of the last well with a background subtracted absorbance greater than 2 times the blank well average.

### Enzyme-linked Immunospot (ELISPOT) Assay

Enzyme-linked immune absorbent spot (ELISpot) assays were performed as previously described. Briefly, mouse splenocytes were stimulated with B-poly-S reagent (Cellular Technology Limited) for 4 days. MultiScreen HTS IP filter ELISpot plates (Millipore Sigma) were coated with 1.5 μg/well of rHA and incubated overnight with three-fold dilutions of stimulated splenocytes starting at 3x10^5^ cells/well. The plates were washed the next day and incubated with enzyme conjugated goat anti–mouse IgG secondary antibody (diluted 1:4,000) at 37°C for 2 h, followed by incubation with 5-bromo-4-chloro-3-indolyl phosphate (BCIP)/nitro blue tetrazolium (NBT) 1-step solution (Thermo Fisher Scientific) for 10 minutes to develop spots. The plates were washed and air dried prior to image acquisition and automated spot counting using the BioSpot Analyzer with ImmunoSpot 7.0.38.2 software (CTL, Shaker Heights, OH, USA). Number of ASC was normalized to spots per 1 × 10^6^ splenocytes.

### Viral lung titers

Plaque assays were performed as previously described (Allen & Ross, 2022; Shi et al., 2024). Briefly, lung tissues were weighed, homogenized in 10% (wt./vol) growth medium and centrifuged to remove debris. Ten-fold serial dilutions of the clarified lung homogenates were incubated with 90% confluent MDCK cell monolayers in 6 well plates at 37°C for 1 h. Wells were washed, overlaid with 0.8% agarose in media with TPCK-trypsin, and incubated for 3 days at 37°C with 5% CO2. The cells were then fixed with 10% formalin solution, stained with crystal violet, and the number of plaques were counted and expressed as PFU per gram of lung tissue.

### Bulk B-cell receptor mRNA sequencing

RNA was isolated from mouse splenocytes using RNeasy Mini kit (Qiagen). BCR libraries were prepared using NEBNext Immune sequencing kit (mouse) (New England Biolabs, City, State, USA), using manufacturer’s protocol. Briefly, RNA with an RNA integrity number over 7 were used to synthesize cDNA with a template switching oligo overhang and a biotin tag. cDNA was further purified using the biotin tag. Two rounds of nucleic acid amplification using the polymerase chain reactions (PCR) followed by PCR product cleanup steps were performed to selectively amplify the mouse BCR sequences along with the addition of adaptors containing 8bp long unique dual index combinations to the amplicon ends to accomplish multiplexing. The size and purity of the libraries were confirmed using Tapestation 4150 (Agilent Technologies) and quantified using dsDNA high sensitivity assay kit (Denovix). Libraries were normalized to 2nM, pooled and diluted to 650pM with 15% phiX spike. 20uL of the final library was run on Illumina Nextseq 2000 using P1 XLEAP-SBS (600 cycles) reagents.

### BCR repertoire sequence analysis

Sequencing data were processed using the nf-core/airrflow pipeline (Gabernet et al., 2024) The workflow with the NEBNext Immune Sequencing Kit-specific workflow (https://nf-co.re/airrflow/5.1.1/docs/usage/#nebnext-immune-sequencing-kit). Unique molecular identifiers (UMIs) were used to group reads originating from the same template molecule and generate consensus sequences, thereby minimizing PCR amplification bias and sequencing errors. The workflow incorporates pRESTO (Vander Heiden et al., 2014) for UMI-based sequence processing and assembly, IgBLAST (Ye et al., 2013) and Change-O (Gupta et al., 2015) for germline gene assignment and sequence processing, SCOPer (Nouri & Kleinstein, 2020) for clonal inference, and alakazam (Stern et al., 2014) for repertoire analysis. Repertoire characteristics, including V gene family usage (%), immunoglobulin isotype distribution (%), complementarity-determining region 3 (CDR3) length, and isotype-specific somatic hypermutation (SHM) frequencies, were evaluated. Clonal diversity and evenness were assessed using generalized Hill diversity indices, with exponential Shannon entropy (q = 1) and Simpson evenness (q = 2), respectively. To account for differences in sequence sampling depth across samples, diversity estimates were obtained using 200 bootstrap repetitions at a standardized sampling depth, as implemented in the alakazam package.

### Statistical Analysis

Comparisons of the binding (ELISA) and functional (HAI) serum antibody titers as well as of the enumerations of the ASCs at the different time points were investigated by two-way ANOVA using GraphPad Prism 10 (RRID: SCR_002798, San Diego, CA, USA). Obtained p values equaling or lower than 0.05 were considered statistically significant.

## RESULTS

### Primary Infections and Vaccinations

To establish influenza immune memory, BALB/cJ mice were infected intranasally with one of three H3N2 influenza viruses: A/Port Chalmers/1/1973 (PC/73), A/Panama/2007/1999 (PN/99), or A/Switzerland/9715293/2013 (SW/13) (Figure 1). No mice exhibited clinical signs of disease, although mice infected with PC/73 experienced transient weight loss of up to 5% by day 3 post-infection before recovering (Supplementary Figure 2). Fourteen days after infection, all mice had seroconverted to their respective infecting virus (Figure 2). Naïve and pre-immune mice were subsequently immunized with recombinant COBRA NG5 or wild-type HK/19 HA formulated with Alhydrogel and boosted 30 and 60 days after the primary vaccination (Figure 1). Serum samples collected 14 days after each immunization were evaluated for antibody binding against a panel of ten H3 HA antigens (Figure 3).

**Figure 1.**
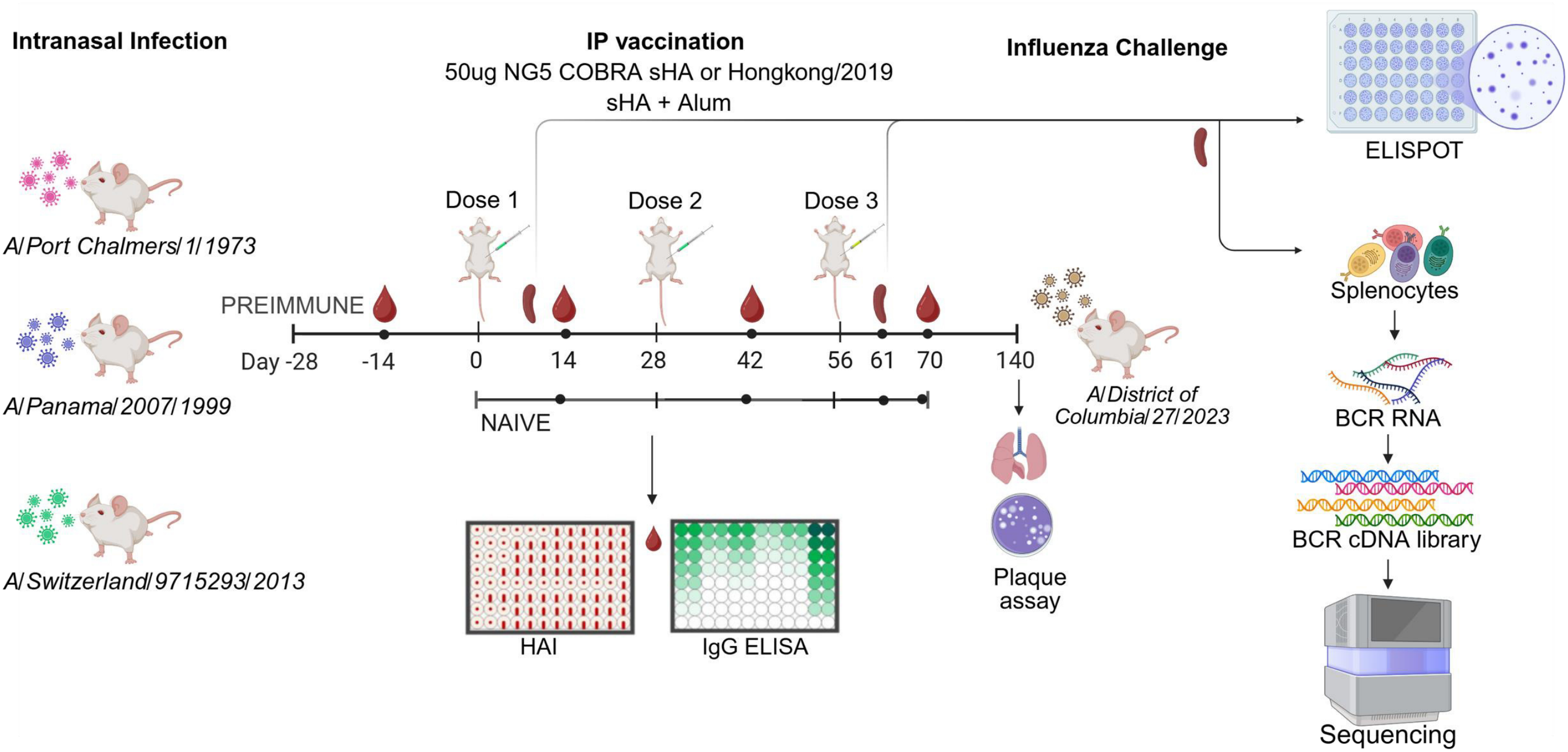
Mouse vaccination and challenge timeline. BALB/c mice (n=30/group) were intranasally infected with A/Port Chalmers/1/1973 (PC/73), A/Panama/2007/1999 (PN/99), or A/Switzerland/9715293/2013 (SW/13) to establish pre-immune backgrounds; naïve groups (n=7/group) were included as control. Mice were vaccinated intraperitoneally with three doses of either 50 µg NG5 COBRA HA or wild-type A/Hong Kong/2671/2019 sHA formulated with alum. Blood was collected at days 14, 42 and 70, processed and sera was aliquoted for use in for hemagglutination inhibition (HAI) and anti-HA ELISA. Spleens were collected on day 14 and 61, processed, stored, and used for B cell ELISPOT assays. At day 140, mice were challenged intranasally with 1.75×10^6^ pfu/50µL of A/District of Columbia/27/2023. Mice were evaluated for weight loss, clinical signs, and mortality over a 14-day period. Lungs were collected from n=3 mice in each group on day 143. The study was terminated on day 148.

**Figure 2:**
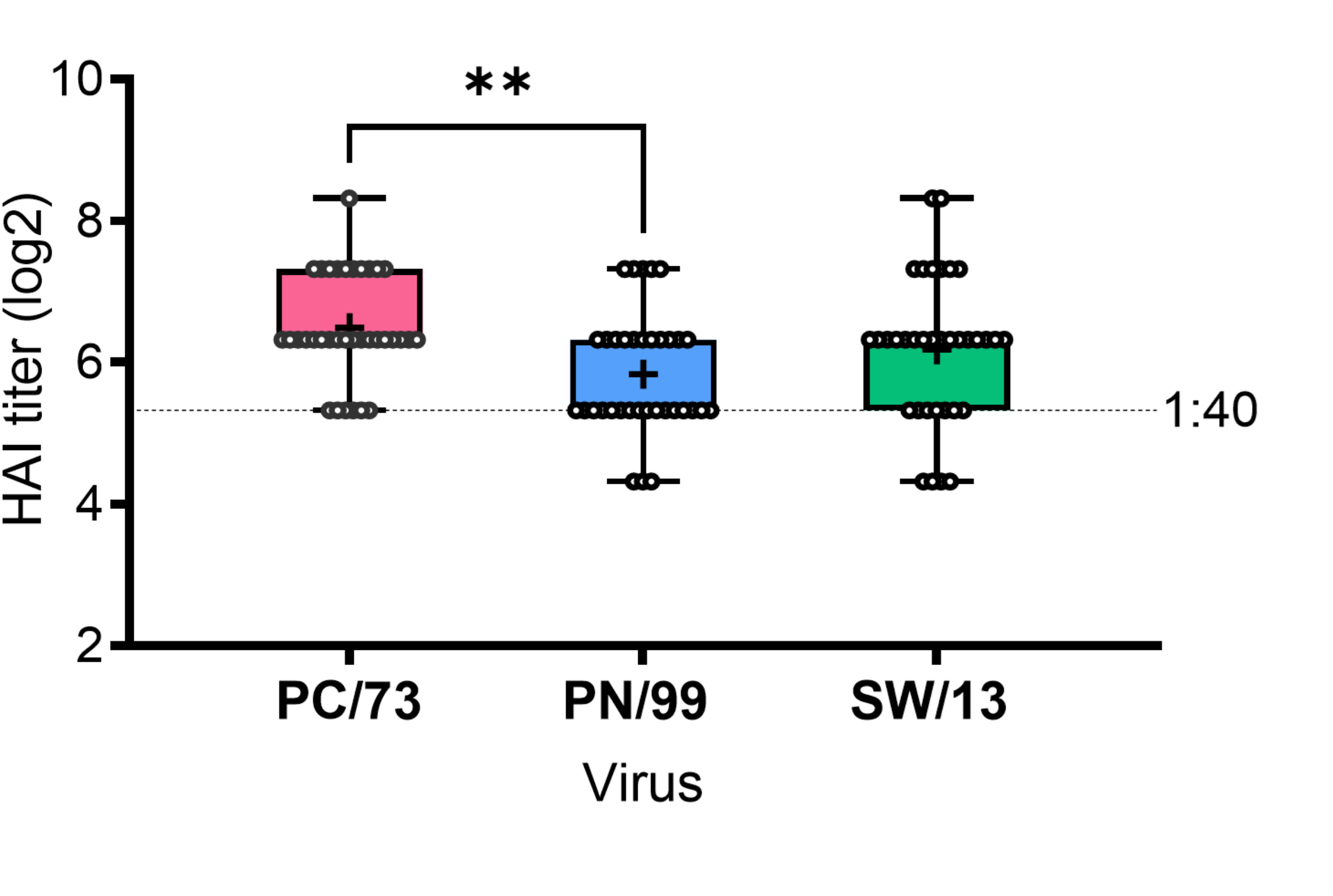
HAI responses following H3N2 preimmune infection. Mice (n=30/group) were intranasally infected with one of three H3N2 influenza viruses and monitored for morbidity and mortality. Mice received 1 × 10^4 PFU of A/Port Chalmers/1/1973 (PC/73), 1 × 10^5 PFU of A/Panama/2007/1999 (PN/99), or 1 × 10^5 PFU of A/Switzerland/9715293/2013 (SW/13) in 50 µL PBS. Sera collected 14 days post-infection were analyzed by hemagglutination inhibition (HAI) assay against the viruses used for preimmune infection. Log₂ transformed HAI titers are shown on the y-axis. The x-axis indicates the virus used in the HAI assay. Boxes represent the interquartile range, the error bars indicate the full range, each dot represents an individual mouse, and “+” denotes the mean. The dotted line represents an HAI titer of 1:40. Kruskal-Wallis tests with multiple comparisons test was used to determine the statistical differences between groups (*=p <0.05, **=p <0.01, ***=p <0.001, ****=p <0.0001).

**Figure 3:**
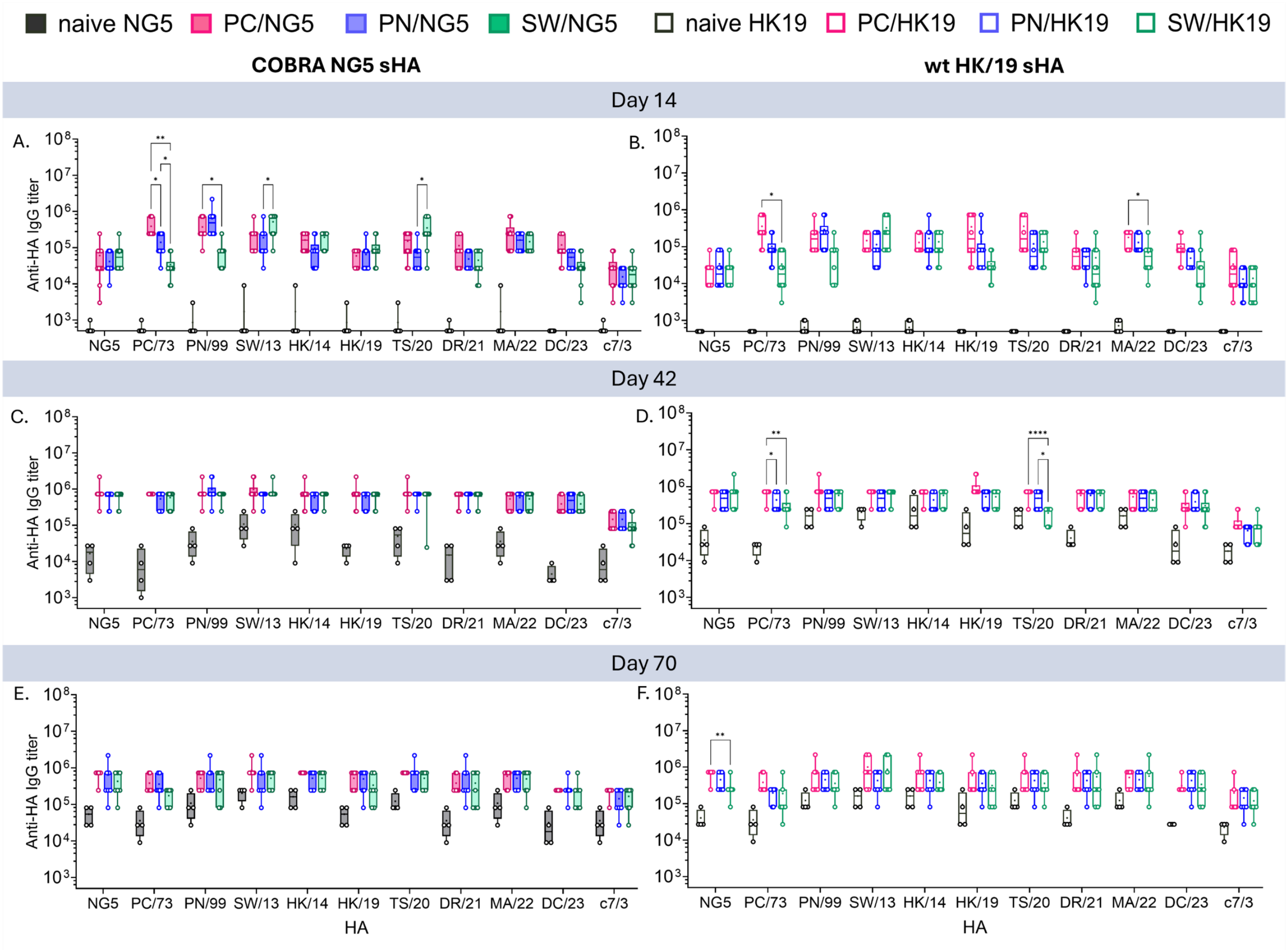
Total Anti-HA IgG antibody titers. Mouse sera were collected 14 days after each vaccination and assayed for total IgG anti-HA antibodies against a panel of H3 HA proteins. The x-axis represents each HA protein assessed: COBRA NG5, PC/73, PN/99, SW/13, HK/14, HK/19, TS/20, DR/21, MA/22, DC/23, and chimeric 7/3 HA. Endpoint dilution titers are plotted on the y-axis. Boxes represent the interquartile range, error bars indicate the full range and each dot represents an individual mouse. Mice vaccinated with NG5 and HK/19 HA are represented by solid (A, C, E) and open boxes (B, D, F). Mice pre-immune to PC/73 (Pink), PN/99 (Blue), or SW/13 (Green). Statistical significance between groups was determined using two-way ANOVA with Tukey’s multiple comparisons test. A p-value < 0.05 was considered statistically significant (*p < 0.05, **p < 0.01, ***p < 0.001, ****p < 0.0001). For pre-immune groups, the number of sera tested after the first and second vaccination (n = 10) after vaccinations and third vaccination (n = 7), and for naïve groups, n=7 after vaccination 1, n=4 after second and third.

Following a single vaccination, naïve mice had low to undetectable anti-HA antibody titers regardless of the vaccine antigen administered (Figure 3A-B). Antibody titers increased by approximately 1–2 log_10_ following the second and third immunizations (Figure 3C–F). In contrast, pre-immune mice exhibited robust anti-HA antibody responses after a single vaccination, with endpoint titers ranging from 10^4^ to 10^6^, irrespective of whether they received COBRA NG5 or HK/19 HA (Figure 3A-B). Antibody responses were initially biased toward the imprinting virus, with each pre-immune group exhibiting higher mean antibody titers against the HA homologous to the primary infecting strain than the other pre=immune groups. Notably, SW/13-preimmune mice exhibited significantly lower antibody titers against PC/73 HA (approximately one log lower) and PN/99 HA than their respective homologous primed groups.

Following the second vaccination, bias in the anti HA-titer to the pre-immunity infection homologous HA was seen to be overcome in the mice receiving COBRA NG5 vaccination, but among the mice receiving HK/19sHA, those pre-immune to PC/73 continued to exhibit significantly higher antibody titers against PC/73 HA than the other pre-immunity mice (Figure 3C-D). After the third vaccination, no significant differences in total anti-HA IgG titers against any of the three HA proteins were detected between mice pre-immune to any of the three H3N2 influenza viruses, irrespective of the vaccine administered (Figure 3E-F).

Following each vaccination, the three pre-immunity groups exhibited similar anti-HA antibody titer profiles across the panel of H3N2 HA antigens representing viruses circulating between 2014 and 2021 (Figure 3A–F). However, among mice vaccinated with wild-type HK/19 HA, we observe lower antibody titers against NG5, TS/20, and MA/22 HAs in SW/13-preimmune mice than PC/73-preimmune mice (Figure 3B, D, F; Supplementary Figure 3A–B). Furthermore, although the differences were not statistically significant, vaccination with COBRA NG5 HA consistently elicited higher median antibody titers across the H3 HA panel than vaccination with wild-type HK/19 HA, particularly in PN/99- and SW/13-preimmune mice (Supplementary Figure 3A–B).

### Historical H3N2 influenza viruses elicit immune memory responses that influence HA vaccine induced antibodies

Sera collected 14 days after each vaccination were analyzed for hemagglutination inhibition (HAI) activity against a panel of H3N2 influenza viruses isolated between 2014 and 2023 (Figure 4). Naïve mice vaccinated with either COBRA NG5 or HK/19 sHA exhibited little to no detectable HAI activity against any of the H3N2 viruses following the primary immunization (Figure 4A-B), with only modest increases after the second and third vaccinations (Figure 4C–F). In contrast, mice with pre-existing immunity to PC/73, PN/99, or SW/13 generated robust HAI activity against the homologous virus and detectable cross-reactive responses to antigenically drifted H3N2 strains following a single vaccination with either COBRA NG5 or HK/19 sHA (Figure 4A-B). Booster immunizations further increased HAI titers across all pre-immunity groups and against all the H3N2 viruses (Figure 4C–F).

**Figure 4:**
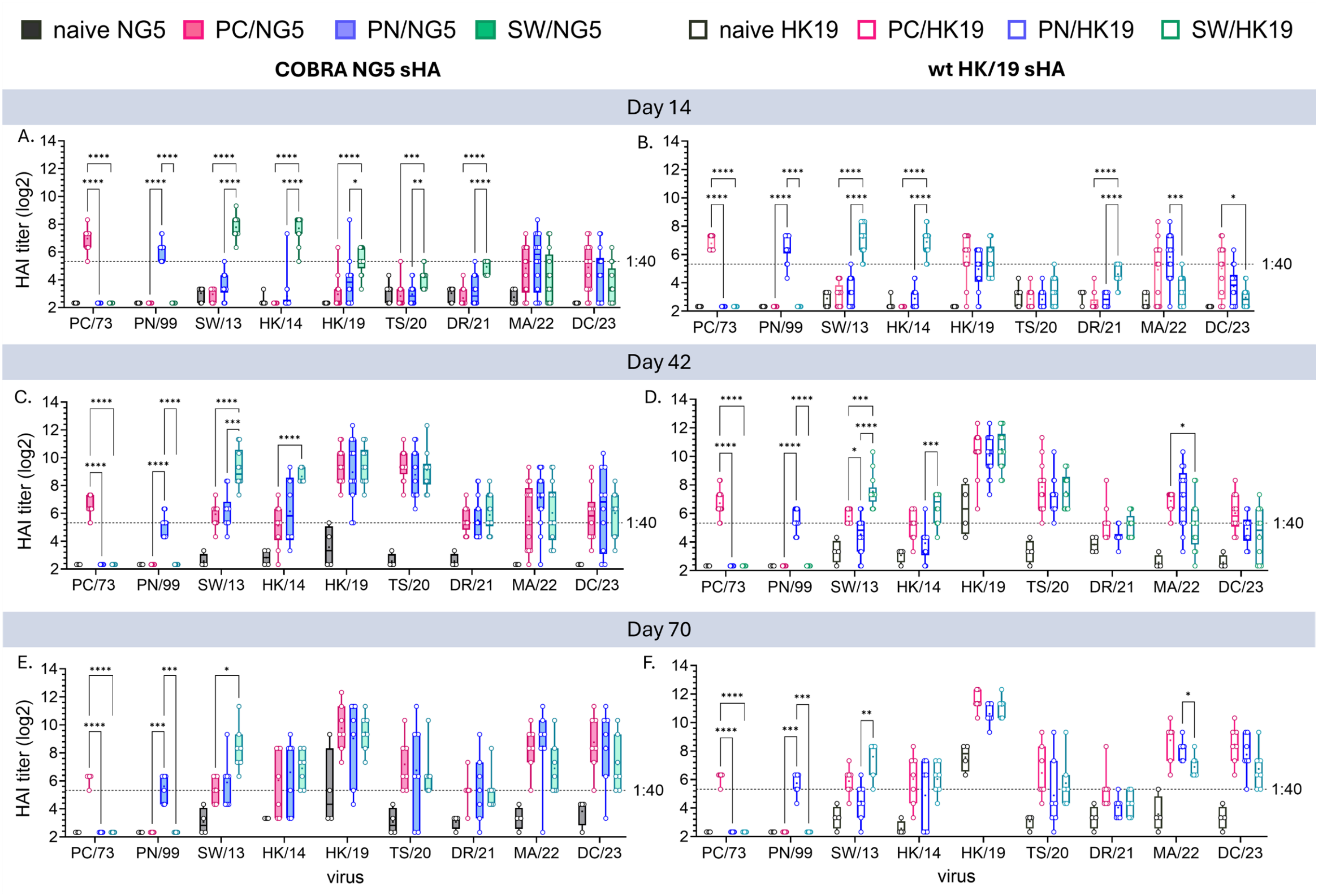
HAI titers post prime, boost, and third dose vaccinations. Hemagglutination activity inhibiting antibodies in mouse sera tested against a panel of H3N2 viruses represented on the x-axis: A/Port Chalmers/1/1973 (PC/73), A/Panama/2007/1999 (PN/99), A/Switzerland/9715293/2013 (SW/13), A/Hong Kong/4801/2014 (HK/14), A/Hong Kong/2671/2019 (HK/19), A/Tasmania/503/2020 (TS/20), A/Darwin/9/2021 (DR/21), A/Massachusetts/18/2022 (MA/22), and A/District of Columbia/27/2023 (DC/23). HAI titers (Log₂) are shown on the y-axis. Boxes represent the interquartile range, error bars indicate the full range, each dot represents an individual mouse, and “+” denotes the mean. Mice vaccinated with COBRA NG5 and HK/19 sHA are represented by solid (A, C, E) and open boxes (B, D, F), respectively. Mice pre-immune to PC/73 (Pink), PN/99 (Blue), or SW/13 (Green) are represented by colored bars. The dotted line represents an HAI titer of 1:40. Statistical significance between groups was determined using repeated measures two-way ANOVA with Tukey’s multiple comparisons test. A p-value < 0.05 was considered statistically significant (*p < 0.05, **p < 0.01, ***p < 0.001, ****p < 0.0001). For preimmune groups, the number of sera tested after the first and second vaccination (n = 10) after vaccinations and third vaccination (n = 7), and for naïve groups, n=7 after first vaccination, n=4 after second and third.

Following a single vaccination, mice pre-immune to SW/13 had significantly higher HAI titers than mice pre-immune to PC/73 or PN/99 against antigenically related H3N2 viruses circulating between 2014 and 2021, more pronounced in mice vaccinated with COBRA NG5 (Figure 4A). However, the HAI titers were lower against the more recently emerged MA/22 and DC/23 strains than mice pre-immune to PC/73 or PN/99, and the difference was significant in mice vaccinated with wildtype HK/19 sHA (Figure 4B). Following the second and third immunizations with the COBRA NG5 HA, mice pre-immune to PC/73 or PN/99 were seen to develop higher HAI titers against the 2014-2021 viruses, rising to values comparable to vaccinated mice pre-immune to SW/13 (Figure 4C, E). Although repeated vaccination with HK/19 HA increased the HA titers in the SW/13 pre-immune mice, it did not eliminate the difference in the HAI titers against MA/22 compared to mice pre-immune following the second and third vaccinations (Figure 4D, F). Consistent with the ELISA findings, COBRA NG5 HA vaccinated mice generally had on average higher HAI titers against the panel of H3N2 influenza virus than mice vaccinated with the HK/19 HA (Supplementary Figure 4A, B).

### Historical H3N2 influenza viruses elicit immune memory responses that influence HA-specific antibody secreting cells (ASC) post vaccination

Antibody-secreting cell (ASC) responses were quantified by ELISpot using splenocytes collected 5 days after the first or third vaccination and stimulated *in vitro* with H3 HA antigens from contemporary H3N2 viruses (TS/20, DR/21, MA/22, and DC/23) (Figure 5). Naïve mice vaccinated with COBRA NG5 HA generated fewer than 100 HA-specific ASCs per million splenocytes following a single immunization (Figure 5A). After three vaccinations, ASC frequencies increased to approximately 500–700 ASCs per million splenocytes (Figure 5C).

**Figure 5:**
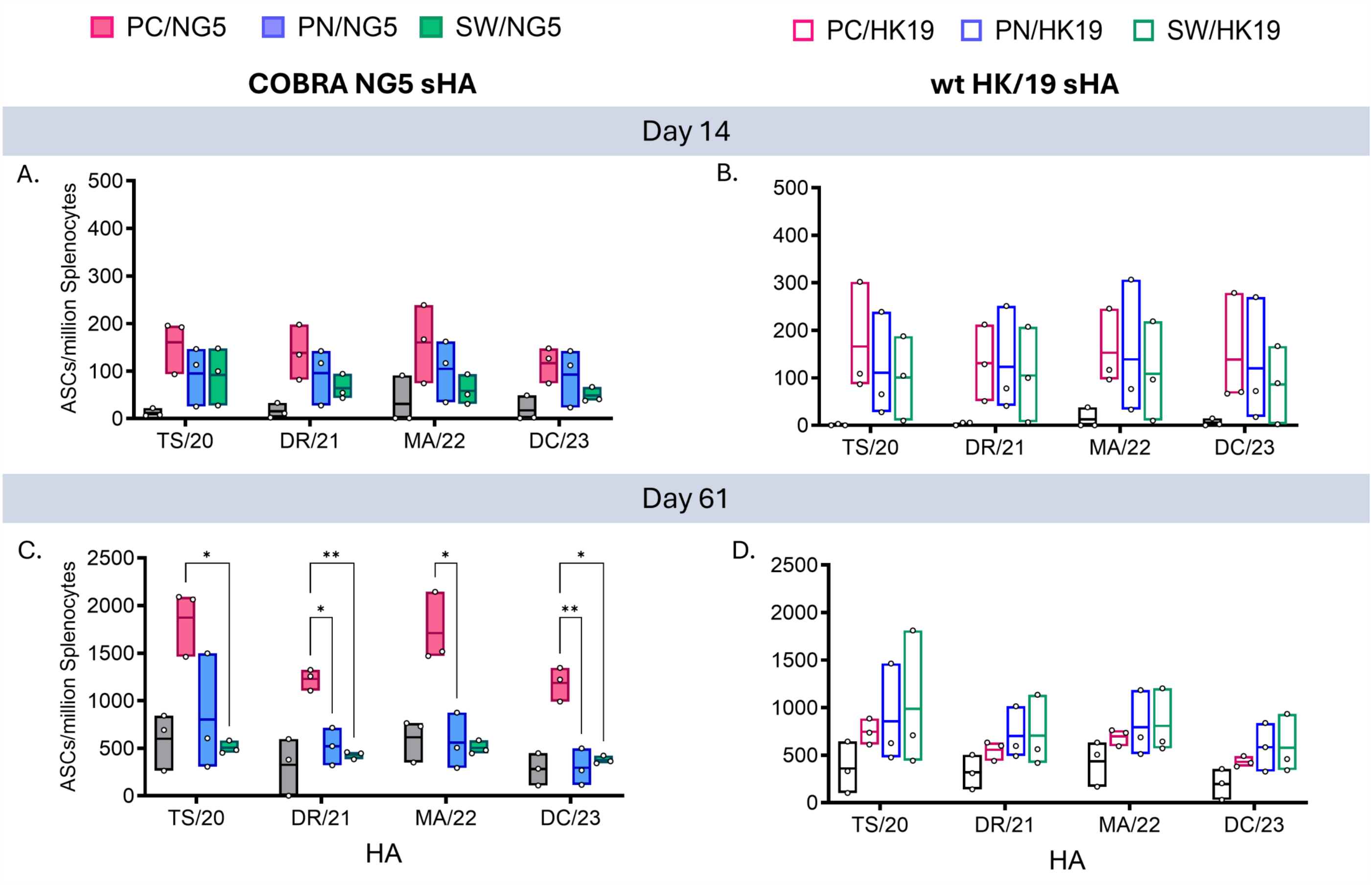
Frequency of HA-specific antibody-secreting cells following vaccination. ELISPOT assays were performed using splenocytes harvested 14 days after the first vaccination and 5 days after the third vaccination to quantify antigen-specific antibody-secreting cells (ASCs). Splenocytes were stimulated for antibody secretion for 5 days in culture. Assays were conducted against H3 HA antigens derived from modern H3N2 viruses: TS/20, DR/21, MA/22, DC/23. The number of ASCs was quantified, normalized to per million splenocytes, and plotted for each group. Boxes represent the range of values with the line in the middle representing the mean and each dot representing an individual mouse. Mice vaccinated with COBRA NG5 or HK/19 HA are represented by solid (A, C) and open boxes (B, D), respectively. Mice pre-immune to PC/73 (Pink), PN/99 (Blue), or SW/13 (Green) are represented by colored bars. Statistical significance between groups was determined using repeated measures two-way ANOVA with Tukey’s multiple comparisons test (*p < 0.05, **p < 0.01, ***p < 0.001, ****p < 0.0001).

In contrast, mice with pre-existing H3N2 immunity generated ∼100–200 HA-specific ASCs per million splenocytes following a single NG5 HA vaccination (Figure 5A), which increased to ∼500–2,000 ASCs per million following the third immunization (Figure 5C). Among the pre-immune groups, mice pre-immune to PC/73 vaccinated with COBRA NG5 HA had the highest ASC frequencies (∼1,500–2,000 ASCs per million splenocytes), which were significantly greater than mice pre-immune to PN/99 or SW/13 (Figure 5C). Naïve and pre-immune mice vaccinated with wild-type HK/19 HA had ASC frequencies comparable to those observed in the corresponding NG5-vaccinated groups after a single immunization (Figure 5B). Following the third vaccination, ASC frequencies increased to ∼500–1,000 ASCs per million splenocytes but remained lower than mice pre-immune to PC/73 vaccinated with COBRA NG5 HA (Figure 5D).

### Mice infected with different historical H3N2 influenza viruses influenced morbidity following DC/23 influenza virus challenge following HA vaccination

Pre-immune and vaccinated mice were challenged intranasally with 1.75 × 10⁶ PFU of the H3N2 influenza virus A/District of Columbia/27/2023 (DC/23) and monitored for morbidity and mortality (Figure 6). No mortality was observed in any group following challenge. However, mice pre-immune to PC/73 and vaccinated with either COBRA NG5 or wild-type HK/19 HA had transient weight loss, reaching ∼5% of their original body weight by day 3 post-challenge before recovering (Figure 6A-B; Table 1). In contrast, PN/99- or SW/13-preimmune mice vaccinated with either COBRA NG5 or HK/19 HA maintained their body weight with no clinical signs of disease following DC/23 challenge. Infectious virus was not detected in the lungs of any mice at 3 days post-challenge (Figure 6C).

**Figure 6:**
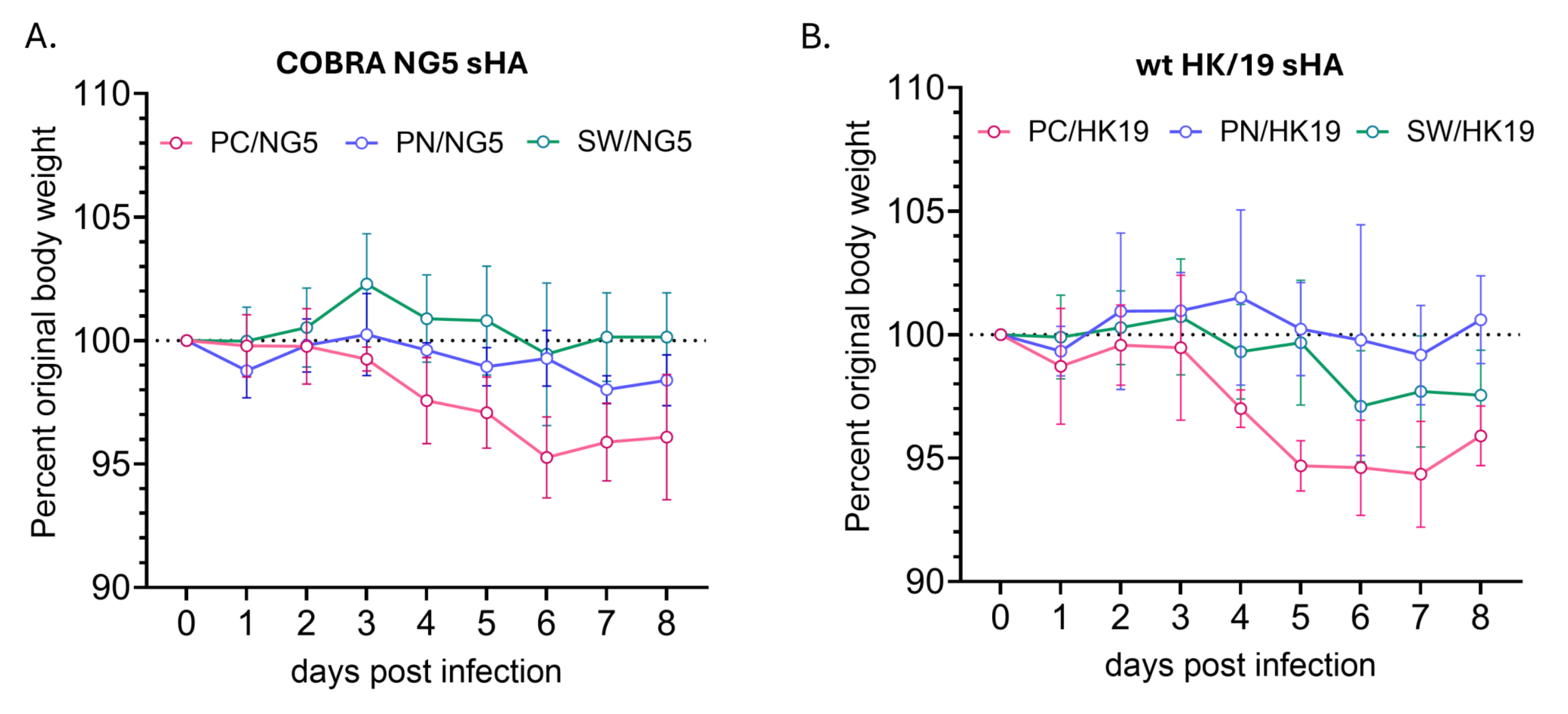
Morbidity and mortality following H3N2 influenza virus challenge. Vaccinated mice were challenged intranasally with 1.75×10^6^ pfu/50µL of the H3N2 influenza virus, A/District of Columbia/27/2023 (DC/23). Weight loss following challenge is shown for mice vaccinated with COBRA NG5 HA (A) or wild-type HK/19 HA (B). Percent of original weight on the y-axis and x-axis indicates the number of days post infection (dpi). Mice pre-immune to PC/73, PN/99, or SW/13 are represented by pink, blue, and green lines, respectively. The dots represent the mean value, and the error bars represent the standard deviation. (C) shows viral titers measured by plaque assay in lung tissues collected 3 days post-challenge. Log10 transformed value of viral plaques per gram of lung tissue is plotted on the y-axis, and the x-axis represents the groups of mice. Each dot represents an individual mouse. Statistical significance between groups was determined using one-way ANOVA with Tukey’s multiple comparisons test (*p < 0.05, **p < 0.01, ***p < 0.001, ****p < 0.0001). *n* = 7 for weight measurements from days 0–3 post-infection (dpi), *n* = 4 for subsequent time points, and *n* = 3 for plaque assays.

### BCR repertoire diversity impacted by pre-immunity and vaccination

Spleens were collected 5 days after the third vaccination or 14 days following the pre-immune infection for B-cell receptor (BCR) repertoire analysis (Figure 7). RNA was isolated from splenocytes, and BCR libraries were amplified and sequenced. The immunoglobulin heavy chain gene IGHV family distribution shows a predominance of IGHV1 and IGHV5 from mice that received only the pre-immune infection or only vaccination. Mice that received pre-immunization and vaccination, irrespective of the H3N2 influenza strain used to generate the pre-immunity or vaccine antigen, had increase in the expression of the IGHV4 family with a relative decrease in IGHV5 family. The kappa light chains were predominantly of IGKV4, IGKV6, or IGKV8. IGLV1 and IGLV2 lambda light chain families were the most frequently detected. IGHV gene usage profiles were more heterogeneous among pre-immune vaccinated mice than among pre-immune unvaccinated or naïve vaccinated mice (Supplementary figure 5). As expected, the mice that received only pre-immune infections had low abundance of IgG isotype immunoglobulins. All groups that were pre-immune prior to their vaccinations had higher averages of IgG-isotype immunoglobulins than naïve vaccinated mice (Figure 7B). The IgG heavy-chain complementarity-determining region 3 (IgG H-CDR3) length predominantly ranged from 10 to 15 amino acids across all groups, with pre-immune only mice having a narrow peak dominated by 11 amino acid CDR3 length, and all vaccinated mice had a broader CDR3 length distribution (Figure 7C-E). Although no statistically significant differences were observed among the experimental groups, pre-immune vaccinated mice had a trend towards a higher proportion of sequences belonging to expanded clones compared with naïve vaccinated and pre-immune unvaccinated mice (Figure 7F). This was accompanied by a trend toward lower Shannon diversity and Simpson evenness (Figure 7G–H). Among the pre-immune vaccinated groups, SWHK exhibited the lowest mean Shannon diversity and Simpson evenness. In contrast, pre-immune unvaccinated had consistently high clonal diversity and evenness, with a lower proportion of sequences belonging to expanded clones. Considerable inter-animal variability was observed among the pre-immune vaccinated mice across all the three-repertoire metrics. Somatic hypermutation (SHM) was observed to be low in IgM- and IgD-isotype immunoglobulins, and higher in IgG, IgA and IgE immunoglobulins across all groups (Figure 7I-J). Mice that did not receive any vaccinations had lower SHM than mice that received either of the vaccines (Figure 7K). Although not significant, the naïve vaccine mice had reduced SHM in IgG immunoglobulins than pre-immune vaccinated groups (Figure 7I-J). No difference was observed between mice vaccinated with either HA or between mice infected with any of the three H3N2 viruses used to generate a pre-immune state.

**Figure 7.**
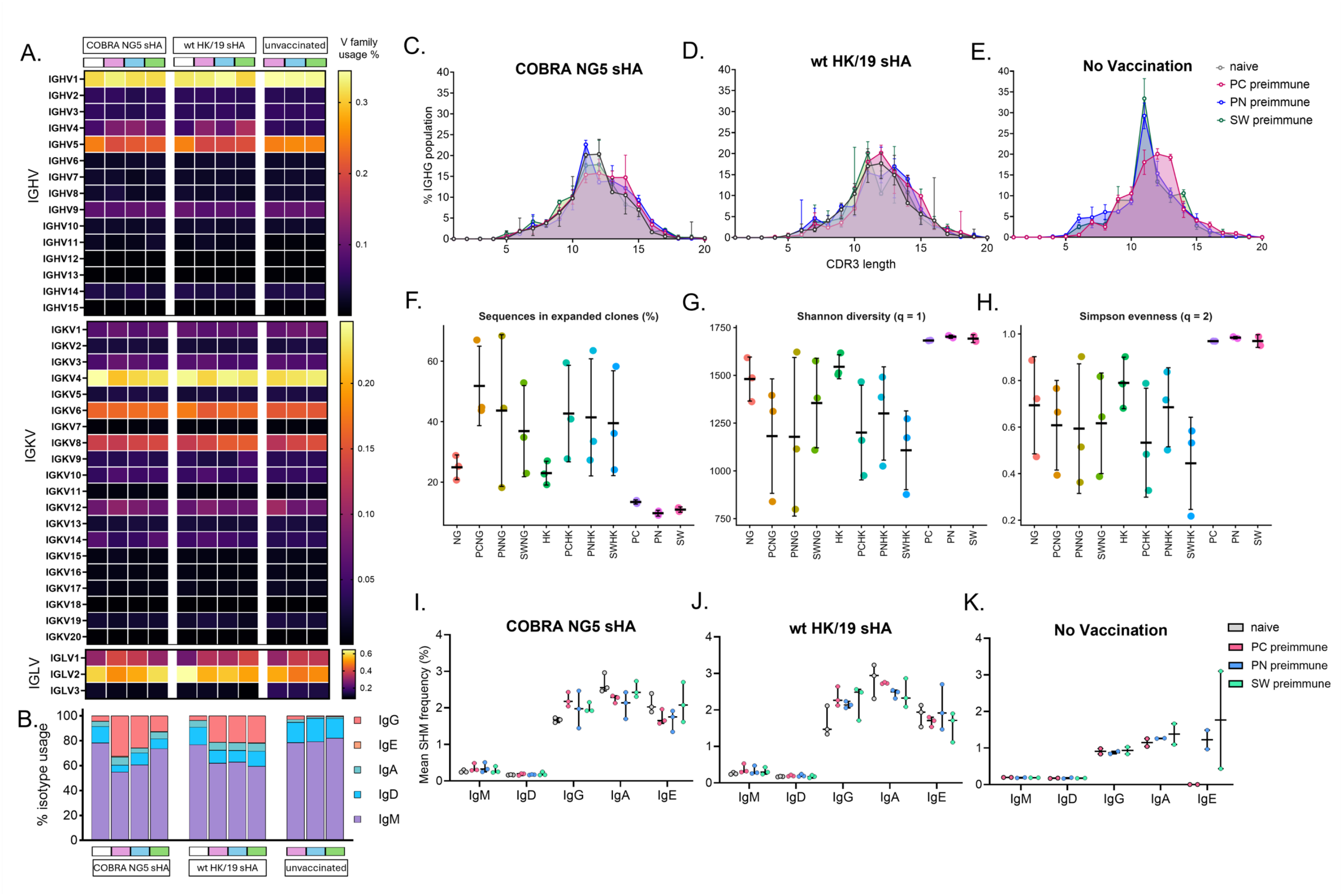
B-cell receptor repertoire characterization following influenza vaccination in mice with distinct preimmunity backgrounds. (A) Heatmaps showing the relative usage of immunoglobulin heavy-chain (IGHV), kappa light-chain (IGKV), and lambda light-chain (IGLV) variable gene families. (B) Relative distribution of immunoglobulin heavy-chain isotypes (IgM, IgD, IgG, IgA, and IgE). (C–E) Distribution of heavy-chain complementarity-determining region 3 (CDR3) lengths in mice vaccinated with COBRA NG5 sHA (C), wild-type HK/19 sHA (D), or unvaccinated mice (E). (F) Percentage of sequences belonging to expanded clones, defined as clones containing two or more sequences. (G) Clonal diversity measured using the Shannon diversity index (Hill number, q=1). (H) Clonal evenness measured using Simpson evenness (q=2). (I–K) Mean somatic hypermutation (SHM) frequencies across immunoglobulin isotypes in mice vaccinated with COBRA NG5 HA (I), wild-type HK/19 HA (J), or unvaccinated mice (K). Diversity and evenness estimates were obtained using 200 bootstrap repetitions at a standardized sequence sampling depth. Individual data points in panels F–H represent individual mice. Data are presented as mean ± SD where indicated. Statistically significant differences were not detected among groups in panels F–H.

## DISCUSSION

The goal of this study was to better understand H3N2 influenza virus immune imprinting affects HA vaccine induced immune responses. Therefore, mice were imprinted via viral infection with one of three different historical H3N2 influenza viruses to establish immune memory. The effect of these different immune memory backgrounds was analyzed for how they affected vaccine-induced humoral immune responses following vaccination with recombinant HA proteins. Three H3N2 influenza viruses were selected to establish the immune memory representing three antigenically distinct influenza virus eras. A/Port Chalmers/1/1973 (PC/73), representative of H3N2 viruses circulating between 1973 and 1975, was an antigenically distinct descendant of the 1968 Hong Kong pandemic virus. A/Panama/2007/1999 (PN/99), representative of viruses circulating between 1999 and 2003, belonged to the A/Sydney/5/1997 (SY97)-like antigenic cluster. Both strains predate the modern alphanumeric H3N2 clade nomenclature and are therefore described in terms of their historical antigenic relationships. In contrast, A/Switzerland/9715293/2013 (SW/13), representative of viruses circulating between 2014 and 2016, belonged to genetic clade 3C.3a.

Early life influenza virus immune imprinting is a critical phenomenon where the first influenza virus exposure(s) shapes lifelong immune responses. Thomas Francis called this phenomenon, Original Antigenic Sin (OAS) (Francis, 1960), but today this is often referred to as Immune Imprinting. This imprinting involves the establishment of immune memory to influenza viral antigens early in life, primarily targeting the hemagglutinin (HA) protein, which may limit the effectiveness of immune responses to future drifted strains. The first exposure(s) to influenza virus antigens can generate an immune dominance to the imprinting viruses or viral proteins that typically occurs via initial infection(s) or vaccination(s) during the first 6 to 24 months of life. The result of these exposures is a dominant, long-lasting immune cell memory. Immune imprinting has significant implications on vaccine development, particularly for next-generation broadly reactive or universal influenza vaccines. As each generation is born, these children are imprinted with immune memory responses based upon the circulating strains during early childhood that results in a large variety of imprinted immune memory cells and restricts the flexibility of future antibody production to effectively neutralize future circulating strains, even when vaccinated with contemporary vaccines. As the viruses antigenically drift over time, these future variants will be different from the strains circulating at the time of early childhood imprinting and the immune system can “back-boost” antibodies against these first viruses, rather than generating antibodies and memory immune cells to these new variant(s). Our observations suggest that natural infections may be better than antigen priming in being able to prime the immune system better and resulting in the preferential recruitment and expansion of broadly reactive antigen-experienced B-cell populations following subsequent vaccinations.

The three H3N2 viruses used to establish pre-immunity in this study represent progressive antigenic drift across four decades of H3N2 evolution. The HA proteins of PC/73, PN/99, and SW/13 share approximately 86%, 91%, and 96% amino acid identity, respectively, with the vaccine antigens. The sequence diversity between the vaccine antigens and the HA proteins of the viruses used for the primary infection is represented in Supplementary Figure 1. An infection prior to vaccination, irrespective of the strain, was found to result in significantly higher antibody titers than naïve vaccinations (Figure 3). Consistent with immune imprinting, the highest antibody titers in each pre-immunity group were directed against the HA antigen homologous to the primary infecting virus. Moreover, the primary infecting virus significantly influenced the breadth of HA head-specific antibody responses following vaccination, which was more pronounced after the first vaccination. When the pre-immunity strain was antigenically similar to the vaccine antigen, HAI responses were strongest against closely related viruses but were reduced against more antigenically distant and recently emerged strains.

Previous studies have demonstrated that memory B cells generated during primary influenza infection are preferentially recalled following subsequent antigen exposure, often limiting recruitment of naïve B cells targeting novel epitopes (Cobey, 2024; Kaku et al., 2022; Tas et al., 2022; Wong & Bhattacharya, 2019). Our findings are consistent with this phenomenon. In SW/13-preimmune mice, the greater antigenic similarity between the imprinting virus and the vaccine antigens may have preferentially promoted the recall of preexisting memory B cells targeting shared epitopes, resulting in robust antibody responses against antigenically related viruses but comparatively limited reactivity against more recently drifted H3N2 strains. Conversely, vaccination following infection with the more antigenically distant PC/73 strain may have facilitated the recruitment of B-cell clones targeting novel or previously subdominant epitopes, thereby contributing to broader antibody responses against contemporary H3N2 viruses.

Notably, repeated immunization with COBRA NG5 HA appeared to mitigate imprinting-associated bias, as evidenced by improved HAI responses against contemporary H3N2 viruses in PC/73- and PN/99-preimmune mice. In contrast, repeated immunization with wild-type HK/19 HA appeared less effective in overcoming imprinting-associated constraints in SW/13-preimmune mice (Figure 4). Previous studies examining repeated influenza and SARS-CoV-2 vaccination have reported conflicting findings regarding the ability of booster immunizations to modify immune imprinting and broaden antibody responses (Knight et al., 2020; Tortorici et al., 2026). Sherman et al. (Sherman et al., 2020) demonstrated that strategically increasing antigenic divergence across influenza vaccine antigens can redirect immune responses toward protective subdominant epitopes and broaden antibody coverage. Because COBRA antigens are generated through iterative consensus sequence layering, the improved breadth observed following NG5 HA vaccination may reflect enhanced presentation of conserved epitopes shared among antigenically diverse H3 viruses. Although the mechanisms underlying this response remain to be determined, these findings suggest that computationally optimized HA antigens may partially overcome limitations imposed by immune imprinting (Sherman et al., 2020).

Despite complete protection against mortality and the absence of detectable infectious virus in the lungs at day 3 post-challenge, mice with PC/73 pre-immune backgrounds had transient weight loss through day 6 following challenge with A/District of Columbia/27/2023 virus, which was not observed in in PN/99- or SW/13-pre-immune mice (Figure 5). These findings suggest that differences in host inflammatory responses, rather than ongoing viral replication, contributed to the observed weight loss. Similar dissociation between viral burden and morbidity have been reported previously, where early inflammatory and cytokine responses contributed to strain-specific transient immunopathology despite effective viral control (Bull et al., 2023; Damjanovic et al., 2011). These findings are consistent with the possibility that immune imprinting influences the magnitude or kinetics of the recall inflammatory response without compromising vaccine-mediated protection. PC/73 is antigenically distinct from contemporary H3N2 viruses due to decades of antigenic evolution (Lebrec & Burleson, 1994; Lei et al., 2025), arising the possibility that this unique immune imprint influenced the quality of the recall response following challenge, leading to mild transient morbidity despite rapid viral clearance. Additional studies examining inflammatory markers, immune cell responses, and lung pathology will be required to determine the mechanisms underlying this phenotype.

Although BCR repertoire analysis did not reveal distinct repertoire signatures associated with the different pre-immunity backgrounds, vaccination in the presence of pre-existing immunity was associated with trends toward increased clonal expansion, reduced clonal diversity and evenness, and higher IgG somatic hypermutation frequencies than naïve vaccinations (Figure 7). In agreement to our observation, murine influenza HA response in has been reported to be heavily biased towards IGHV1 and IGHV5 families, although this report pertains to C57BL/6 (Wilson et al., 2014). Although overall germline V gene family usage was largely conserved across experimental groups, pre-immune vaccinated mice exhibited a trend toward increased IGHV4 representation accompanied by reduced IGHV5 usage. Interestingly, differential utilization of these gene families has previously been described in murine HA-responsive B-cell repertoires, with preferential usage of IGHV5 (VH7183) during early neonatal development and IGHV4 (VHX24) among clonotypes emerging at later developmental stages (Kienker et al., 1988). The relative enrichment of IGHV4 observed in the present study may similarly reflect selective recruitment or expansion of broadly reactive B-cell clonotypes following antigen re-exposure. However, further characterization of HA-specific B-cell repertoires is required to establish the functional relevance of these changes. Interestingly, although not statistically significant, PC/73-pre-immune mice vaccinated with COBRA NG5 HA had the highest relative IgG abundance, consistent with the higher frequency of HA-specific antibody-secreting cells observed in this group. Although not statistically significant, the observed trends toward increased clonal expansion and reduced repertoire diversity and evenness in pre-immune vaccinated mice may reflect preferential expansion of a subset of B-cell clonotypes following vaccination in the presence of pre-existing immunity. However, the considerable inter-animal variability and limited sample size warrant further investigation to establish these relationships. The absence of distinct global BCR repertoire signatures among the different pre-immunity groups, despite differences in functional antibody responses, suggests that the benefits of antigenically distant imprinting may be determined by the qualitative characteristics of the antigen-specific B-cell response rather than the overall magnitude of repertoire remodeling. Given that bulk BCR sequencing encompasses both antigen-specific and unrelated B-cell populations, future characterization of HA-specific clonotypes may provide greater insight into the mechanisms underlying the enhanced breadth of antibody responses observed following imprinting with older influenza strains.

In conclusion, these findings highlight the importance of prior influenza virus infection in shaping the magnitude and breadth of antibody responses to subsequent HA vaccination. Compared with vaccination alone, priming through influenza virus infection appeared to establish an immune repertoire more conducive to robust and broadly reactive antibody responses upon subsequent vaccination. Importantly, the nature of the imprinting exposure influenced the breadth of vaccine-elicited antibody responses, with mice imprinted with older H3N2 strains developing more robust and broader responses overall, than those imprinted with more contemporary strains. Furthermore, COBRA NG5 HA vaccination tended to elicit broader serological responses than wild-type HK/19 HA vaccination across all pre-immunities, suggesting that computationally optimized HA immunogens may partially overcome the constraints imposed by prior influenza exposure. Collectively, these findings underscore the importance of considering immune history in influenza vaccine design and support the continued development of broadly reactive HA immunogens to improve vaccine performance in populations with diverse influenza exposure histories.

**Supplementary figure 1. Sequence comparison of pre-immune and vaccine H3 HA antigens.** (A) Multiple sequence alignment (MSA) of H3 hemagglutinin (HA) amino acid sequences from the pre-immune viruses, A/Port Chalmers/1/1973 (PC/73), A/Panama/2007/1999 (PN/99), and A/Switzerland/9715293/2013 (SW/13), along with the vaccine antigens wild-type A/Hong Kong/2671/2019 (HK/19) and COBRA NG5 HA. Conserved residues are shown in gray, and amino acid differences are highlighted by colored residues. Sequence variability across aligned HA sequences is highlighted. (B) Table showing the number of amino acid differences between each pair of H3 HA sequences used in this study.

**Supplementary figure 2: Weight loss following pre-immune infection.** Mice were intranasally infected with one of three H3N2 influenza viruses. The graphs A, B and C are graphical representations of percent weight loss with respect to original body weight for mice receiving 1 × 10^4 PFU of A/Port Chalmers/1/1973 (PC/73), 1 × 10^5 PFU of A/Panama/2007/1999 (PN/99), or 1 × 10^5 PFU of A/Switzerland/9715293/2013 (SW/13) respectively. X-axis represents percentage of original body weight and y-axis shows the number of days post infection (dpi).

**Supplementary figure 3. Heatmaps of ELISA titers post vaccination.** Heatmaps representing median values of log transformed ELISA endpoint titers of COBRA NG5 vaccinated (A) and HK/19 sHA vaccinated mice (B). H3N2 HA antigen used for the assay is shown on the y-axis and the x-axis represent preimmunity and vaccination status of the groups.

**Supplementary figure 4. Heatmaps of HAI titers post vaccination.** Heatmaps representing median values of log2 transformed HAI titers of COBRA NG5 HA vaccinated (A) and HK/19 HA vaccinated (B) groups of different preimmunity backgrounds. The H3N2 virus used for the assay is shown on the y-axis and the x-axis represent pre-immunity and vaccination status of the groups.

**Supplementary figure 5. Individual IGHV gene usage across experimental groups.** Heatmap showing the relative usage (%) of the 50 most abundant immunoglobulin heavy-chain variable (IGHV) genes in naïve vaccinated, pre-immune and vaccinated, and pre-immune unvaccinated mice. Each row represents an individual mouse, and each column represents an IGHV gene, arranged by gene family. Color intensity indicates relative gene usage, with blue and red representing lower and higher frequencies, respectively. Biological replicates are grouped by pre-immunity background and vaccination status (n = 2–3 mice per group).

## REFERENCES

Allen, J. D., Caetano, C., Sands, C. M., Medina, J. M., Thomas, M. H., Lynch, A., & Ross, T. M. (2026). Synthetic TRAC478 emulsion and saponin based adjuvant systems enhance humoral and cellular immune responses elicited by computationally optimized H1 and H3 hemagglutinin subunit vaccines. Vaccine, 79, 128421. 10.1016/j.vaccine.2026.128421

Allen, J. D., & Ross, T. M. (2022). Bivalent H1 and H3 COBRA Recombinant Hemagglutinin Vaccines Elicit Seroprotective Antibodies against H1N1 and H3N2 Influenza Viruses from 2009 to 2019. J Virol, 96(7), e0165221. 10.1128/jvi.01652-21

Ashraf, M., Stein, A. N., Youhanna, J., Rockman, S., McMahon, M., McGovern, I., Rajaram, S., & Miller, M. S. (2025). The impact of egg adaptation and immune imprinting on influenza vaccine effectiveness. Vaccine, 62, 127393. 10.1016/j.vaccine.2025.127393

Bull, M. B., Ma, F. N., Perera, L. P., Poon, L. L., & Valkenburg, S. A. (2023). Early vaccine-mediated strain-specific cytokine imbalance induces mild immunopathology during influenza infection. Immunol Cell Biol, 101(6), 514–524. 10.1111/imcb.12608

Cobey, S. (2024). Vaccination against rapidly evolving pathogens and the entanglements of memory. Nat Immunol, 25(11), 2015–2023. 10.1038/s41590-024-01970-2

Damjanovic, D., Divangahi, M., Kugathasan, K., Small, C. L., Zganiacz, A., Brown, E. G., Hogaboam, C. M., Gauldie, J., & Xing, Z. (2011). Negative regulation of lung inflammation and immunopathology by TNF-alpha during acute influenza infection. Am J Pathol, 179(6), 2963–2976. 10.1016/j.ajpath.2011.09.003

Ecker, J. W., Kirchenbaum, G. A., Pierce, S. R., Skarlupka, A. L., Abreu, R. B., Cooper, R. E., Taylor-Mulneix, D., Ross, T. M., & Sautto, G. A. (2020). High-Yield Expression and Purification of Recombinant Influenza Virus Proteins from Stably-Transfected Mammalian Cell Lines. Vaccines (Basel), 8(3). 10.3390/vaccines8030462

Edler, P., Schwab, L. S. U., Aban, M., Wille, M., Spirason, N., Deng, Y. M., Carlock, M. A., Ross, T. M., Juno, J. A., Rockman, S., Wheatley, A. K., Kent, S. J., Barr, I. G., Price, D. J., & Koutsakos, M. (2024). Immune imprinting in early life shapes cross-reactivity to influenza B virus haemagglutinin. Nat Microbiol, 9(8), 2073–2083. 10.1038/s41564-024-01732-8

Eisfeld, A. J., Neumann, G., & Kawaoka, Y. (2014). Influenza A virus isolation, culture and identification. Nat Protoc, 9(11), 2663–2681. 10.1038/nprot.2014.180

Ferdinands, J. M., Gaglani, M., Martin, E. T., Monto, A. S., Middleton, D., Silveira, F., Talbot, H. K., Zimmerman, R., & Patel, M. (2021). Waning Vaccine Effectiveness Against Influenza-Associated Hospitalizations Among Adults, 2015-2016 to 2018-2019, United States Hospitalized Adult Influenza Vaccine Effectiveness Network. Clin Infect Dis, 73(4), 726–729. 10.1093/cid/ciab045

Foppa, I. M., Cheng, P. Y., Reynolds, S. B., Shay, D. K., Carias, C., Bresee, J. S., Kim, I. K., Gambhir, M., & Fry, A. M. (2015). Deaths averted by influenza vaccination in the U.S. during the seasons 2005/06 through 2013/14. Vaccine, 33(26), 3003–3009. 10.1016/j.vaccine.2015.02.042

Francis, T. (1960). On the Doctrine of Original Antigenic Sin. Proceedings of the American Philosophical Society, 104(6), 572–578.

Frutos, A. M., Cleary, S., Reeves, E. L., Ahmad, H. M., Price, A. M., Self, W. H., Zhu, Y., Safdar, B., Peltan, I. D., Gibbs, K. W., Exline, M. C., Lauring, A. S., Ball, S. W., DeSilva, M., Tartof, S. Y., Dascomb, K., Irving, S. A., Klein, N. P., Dixon, B. E., . . . Collaborators, C. D. C. I. V. E. (2025). Interim Estimates of 2024-2025 Seasonal Influenza Vaccine Effectiveness -Four Vaccine Effectiveness Networks, United States, October 2024-February 2025. MMWR Morb Mortal Wkly Rep, 74(6), 83–90. 10.15585/mmwr.mm7406a2

Gabernet, G., Marquez, S., Bjornson, R., Peltzer, A., Meng, H., Aron, E., Lee, N. Y., Jensen, C. G., Ladd, D., Polster, M., Hanssen, F., Heumos, S., nf-core, c., Yaari, G., Kowarik, M. C., Nahnsen, S., & Kleinstein, S. H. (2024). nf-core/airrflow: An adaptive immune receptor repertoire analysis workflow employing the Immcantation framework. PLoS Comput Biol, 20(7), e1012265. 10.1371/journal.pcbi.1012265

Gulati, S., Smith, D. F., Cummings, R. D., Couch, R. B., Griesemer, S. B., St George, K., Webster, R. G., & Air, G. M. (2013). Human H3N2 Influenza Viruses Isolated from 1968 To 2012 Show Varying Preference for Receptor Substructures with No Apparent Consequences for Disease or Spread. PLoS One, 8(6), e66325. 10.1371/journal.pone.0066325

Gupta, N. T., Vander Heiden, J. A., Uduman, M., Gadala-Maria, D., Yaari, G., & Kleinstein, S. H. (2015). Change-O: a toolkit for analyzing large-scale B cell immunoglobulin repertoire sequencing data. Bioinformatics, 31(20), 3356–3358. 10.1093/bioinformatics/btv359

Havers, F., Sokolow, L., Shay, D. K., Farley, M. M., Monroe, M., Meek, J., Daily Kirley, P., Bennett, N. M., Morin, C., Aragon, D., Thomas, A., Schaffner, W., Zansky, S. M., Baumbach, J., Ferdinands, J., & Fry, A. M. (2016). Case-Control Study of Vaccine Effectiveness in Preventing Laboratory-Confirmed Influenza Hospitalizations in Older Adults, United States, 2010-2011. Clin Infect Dis, 63(10), 1304–1311. 10.1093/cid/ciw512

Huang, Y., Franca, M. S., Allen, J. D., Shi, H., & Ross, T. M. (2021). Next Generation of Computationally Optimized Broadly Reactive HA Vaccines Elicited Cross-Reactive Immune Responses and Provided Protection against H1N1 Virus Infection. Vaccines (Basel), 9(7). 10.3390/vaccines9070793

Hurwitz, E. S., Haber, M., Chang, A., Shope, T., Teo, S., Ginsberg, M., Waecker, N., & Cox, N. J. (2000). Effectiveness of influenza vaccination of day care children in reducing influenza-related morbidity among household contacts. JAMA, 284(13), 1677–1682. 10.1001/jama.284.13.1677

Jackson, M. L., Chung, J. R., Jackson, L. A., Phillips, C. H., Benoit, J., Monto, A. S., Martin, E. T., Belongia, E. A., McLean, H. Q., Gaglani, M., Murthy, K., Zimmerman, R., Nowalk, M. P., Fry, A. M., & Flannery, B. (2017). Influenza Vaccine Effectiveness in the United States during the 2015-2016 Season. N Engl J Med, 377(6), 534–543. 10.1056/NEJMoa1700153

Kaku, C. I., Bergeron, A. J., Ahlm, C., Normark, J., Sakharkar, M., Forsell, M. N. E., & Walker, L. M. (2022). Recall of preexisting cross-reactive B cell memory after Omicron BA.1 breakthrough infection. Sci Immunol, 7(73), eabq3511. 10.1126/sciimmunol.abq3511

Kienker, L. J., Korostoff, J. M., & Cancro, M. P. (1988). Patterns of Ig V region expression among neonatal hemagglutinin-responsive B cells. Evidence for non-random VH gene representation during later stages of development. J Immunol, 141(10), 3634–3641. https://www.ncbi.nlm.nih.gov/pubmed/3141502

Knight, M., Changrob, S., Li, L., & Wilson, P. C. (2020). Imprinting, immunodominance, and other impediments to generating broad influenza immunity. Immunol Rev, 296(1), 191–204. 10.1111/imr.12900

Kostova, D., Reed, C., Finelli, L., Cheng, P. Y., Gargiullo, P. M., Shay, D. K., Singleton, J. A., Meltzer, M. I., Lu, P. J., & Bresee, J. S. (2013). Influenza Illness and Hospitalizations Averted by Influenza Vaccination in the United States, 2005-2011. PLoS One, 8(6), e66312. 10.1371/journal.pone.0066312

Lebrec, H., & Burleson, G. R. (1994). Influenza virus host resistance models in mice and rats: utilization for immune function assessment and immunotoxicology. Toxicology, 91(2), 179–188. 10.1016/0300-483x(94)90143-0

Lei, H., Xiao, B., Lin, X., Liang, Z., Ling, S., Bai, Y., Dhanasekaran, V., Song, W., Wong, S. S., & Zanin, M. (2025). Chronology of H3N2 human influenza virus surface glycoprotein adaptation from 1968 to 2019 reveals a surge of adaptation between 1997 and 2002. J Virol, 99(11), e0132925. 10.1128/jvi.01329-25

Lu, Y., Welsh, J. P., & Swartz, J. R. (2014). Production and stabilization of the trimeric influenza hemagglutinin stem domain for potentially broadly protective influenza vaccines. Proc Natl Acad Sci U S A, 111(1), 125–130. 10.1073/pnas.1308701110

Ma, Y., Dong, C., Kim, J. K., Zhu, W., Wei, L., Wang, Y., Kang, S. M., & Wang, B. Z. (2025). Impact of influenza immune imprinting on immune responses to subsequent vaccinations in mice. Vaccine, 46, 126670. 10.1016/j.vaccine.2024.126670

Maloney, P., Reeves, E. L., Wielgosz, K., Price, A. M., Natarajan, K., DeSilva, M. B., Dascomb, K., Klein, N. P., Tartof, S. Y., Irving, S. A., Grannis, S. J., Ong, T. C., Weber, Z. A., Schuster, J. E., Zerr, D. M., Michaels, M. G., Boom, J. A., Halasa, N. B., Staat, M. A., . . . Collaborators, C. D. C. I. V. E. (2026). Interim Estimates of 2025-26 Seasonal Influenza Vaccine Effectiveness -United States, September 2025-February 2026. MMWR Morb Mortal Wkly Rep, 75(9), 116–123. 10.15585/mmwr.mm7509a2

Maltseva, M., Keeshan, A., Cooper, C., & Langlois, M. A. (2024). Immune imprinting: The persisting influence of the first antigenic encounter with rapidly evolving viruses. Hum Vaccin Immunother, 20(1), 2384192. 10.1080/21645515.2024.2384192

McLean, H. Q., & Belongia, E. A. (2021). Influenza Vaccine Effectiveness: New Insights and Challenges. Cold Spring Harb Perspect Med, 11(6). 10.1101/cshperspect.a038315

Nouri, N., & Kleinstein, S. H. (2020). Somatic hypermutation analysis for improved identification of B cell clonal families from next-generation sequencing data. PLoS Comput Biol, 16(6), e1007977. 10.1371/journal.pcbi.1007977

Osterholm, M. T., Kelley, N. S., Sommer, A., & Belongia, E. A. (2012). Efficacy and effectiveness of influenza vaccines: a systematic review and meta-analysis. Lancet Infect Dis, 12(1), 36–44. 10.1016/S1473-3099(11)70295-X

Sherman, A. C., Lai, L., Bower, M., Natrajan, M. S., Huerta, C., Karmali, V., Kleinhenz, J., Xu, Y., Rouphael, N., & Mulligan, M. J. (2020). The Effects of Imprinting and Repeated Seasonal Influenza Vaccination on Adaptive Immunity after Influenza Vaccination. Vaccines (Basel), 8(4). 10.3390/vaccines8040663

Shi, H., Zhang, X., Ge, P., Meliopoulos, V., Freiden, P., Livingston, B., Schultz-Cherry, S., & Ross, T. M. (2024). Inactivated influenza virus vaccines expressing COBRA hemagglutinin elicited broadly reactive, long-lived protective antibodies. Hum Vaccin Immunother, 20(1), 2356269. 10.1080/21645515.2024.2356269

Stern, J. N., Yaari, G., Vander Heiden, J. A., Church, G., Donahue, W. F., Hintzen, R. Q., Huttner, A. J., Laman, J. D., Nagra, R. M., Nylander, A., Pitt, D., Ramanan, S., Siddiqui, B. A., Vigneault, F., Kleinstein, S. H., Hafler, D. A., & O’Connor, K. C. (2014). B cells populating the multiple sclerosis brain mature in the draining cervical lymph nodes. Sci Transl Med, 6(248), 248ra107. 10.1126/scitranslmed.3008879

Tas, J. M. J., Koo, J. H., Lin, Y. C., Xie, Z., Steichen, J. M., Jackson, A. M., Hauser, B. M., Wang, X., Cottrell, C. A., Torres, J. L., Warner, J. E., Kirsch, K. H., Weldon, S. R., Groschel, B., Nogal, B., Ozorowski, G., Bangaru, S., Phelps, N., Adachi, Y., . . . Batista, F. D. (2022). Antibodies from primary humoral responses modulate the recruitment of naive B cells during secondary responses. Immunity, 55(10), 1856–1871 e1856. 10.1016/j.immuni.2022.07.020

Taubenberger, J. K., & Morens, D. M. (2010). Influenza: the once and future pandemic. Public Health Rep, 125 Suppl 3(Suppl 3), 16–26. https://www.ncbi.nlm.nih.gov/pubmed/20568566

Tortorici, M. A., Sprouse, K. R., Addetia, A., Brown, J. T., Lee, J., Stewart, C., Merz, B., Harteloo, A., Elias-Warren, A., Chu, H. Y., & Veesler, D. (2026). Repeated COVID-19 vaccine boosters elicit variant-specific memory B cells in humans. Cell Rep, 45(3), 117052. 10.1016/j.celrep.2026.117052

Vander Heiden, J. A., Yaari, G., Uduman, M., Stern, J. N., O’Connor, K. C., Hafler, D. A., Vigneault, F., & Kleinstein, S. H. (2014). pRESTO: a toolkit for processing high-throughput sequencing raw reads of lymphocyte receptor repertoires. Bioinformatics, 30(13), 1930–1932. 10.1093/bioinformatics/btu138

Wilson, J. R., Tzeng, W. P., Spesock, A., Music, N., Guo, Z., Barrington, R., Stevens, J., Donis, R. O., Katz, J. M., & York, I. A. (2014). Diversity of the murine antibody response targeting influenza A(H1N1pdm09) hemagglutinin. Virology, 458-459, 114–124. 10.1016/j.virol.2014.04.011

Wong, R., & Bhattacharya, D. (2019). Basics of memory B-cell responses: lessons from and for the real world. Immunology, 156(2), 120–129. 10.1111/imm.13019

World Health Organization. (2011). Manual for the laboratory diagnosis and virological surveillance of influenza. World Health Organization.

Ye, J., Ma, N., Madden, T. L., & Ostell, J. M. (2013). IgBLAST: an immunoglobulin variable domain sequence analysis tool. Nucleic Acids Res, 41(Web Server issue), W34-40. 10.1093/nar/gkt382

Zhu, S., Quint, J., Leon, T. M., Sun, M., Li, N. J., Yen, C., Tenforde, M. W., Flannery, B., Jain, S., Schechter, R., Hoover, C., & Murray, E. L. (2025). Estimating Influenza Vaccine Effectiveness Against Laboratory-Confirmed Influenza Using Linked Public Health Information Systems, California, 2023-2024 Season. J Infect Dis, 232(5), 1249–1257. 10.1093/infdis/jiaf248

